# A developmentally programmed CELF2/PUS7 regulatory axis tunes mRNA specific translation and tRNA pseudouridine

**DOI:** 10.64898/2026.12.10.773041

**Authors:** Timothy Cater, Nicolas Robalin, Jinny Guo, Josephine Astahoff, Nicole Martinez, Kristen W. Lynch

**Author notes:** Correspondence should be addressed to K.W.L.

## Abstract

Proper cellular function is maintained through the regulation of the proteome in response to external and internal signals. In particular, developmental cues tune gene expression through multiple mechanisms, including regulation of translation elongation. Amongst factors that influence the efficiency of translation elongation is regulation of tRNA abundance and/or modification state. Here we show the developmentally regulated splicing and polyadenylation factor, CELF2, tunes the translation of a cohort of 188 genes during cell stimulation through its control of the RNA modifying enzyme, PUS7. Specifically, we find CELF2 causes shortening of the PUS7 3’UTR, which is necessary and sufficient to reduce PUS7 expression. Furthermore, we observe that CELF2-induced changes in PUS7 expression alters tRNA pseudouridylation within tRNAs cognate to codons found by Ribo-seq to enrich for ribosomes in CELF2-depleted cells. These data indicate that CELF2-driven regulation of PUS7 expression affects tRNA modification state such that mRNAs enriched for codons cognate to PUS7 sensitive tRNAs are translated less efficiently. Lastly, we find the CELF2-PUS7 regulatory axis is preserved across in mouse and humans in multiple other developmental programs where CELF2 is induced, further indicating this regulatory axis is used widely across cell development to tune fine gene expression.

## Introduction

Cells depend on appropriate protein abundance to maintain their function and viability. Importantly, it is widely recognized that the expression of many proteins is not strictly correlated with the expression of the corresponding mRNA; rather, regulation of translation efficiency plays a critical role in determining protein output ^1,2^. Much regulation of translation occurs at the step of translation initiation^3^, thus determining which mRNAs are translated under a given cellular condition. However, the efficiency of translation elongation can also be regulated to determine the extent of protein output.

It has been well documented that the efficiency of translation elongation is influenced by a diverse array of homeostatic and proteostatic signals^4–19^. Classical examples, such as in acute stress, reveal that elongation factors^4,8,9,14^ and/or tRNAs^5,12,20^ are often targeted by signaling kinases^4,15,21^ and decay machinery^5,12^ to globally inhibit elongation. However, recent studies in cancer and/or chronic stress conditions have demonstrated that the elongation efficiency of specific RNAs can be attuned to changes in translation factor(s) levels or activitiy^22–25^. In such cases, the target mRNA coding sequence is usually enriched with sequence elements that are reliant upon the activity or identity of the modulated translation factor^23,25–30^. tRNAs or any of their accessory factors are common targets of regulation in such cancer contexts, as the abundance of tRNAs and efficiency of decoding can impact the rate of translation of mRNAs that are particularly enriched in certain codons^20,22,23,25,27,31,32^. However, mechanistic insight into how normal tissues modulate mRNA elongation rates by way of their tRNAs is vastly underappreciated.

tRNAs are attractive targets for regulation because of the numerous modifications and accessory factors necessary for their function in translation. One of the most abundant tRNA modifications is pseudourine (ψ)^33^. When in the tRNA D-loop and T-loop, pseudouridine has been shown to stabilize tRNA’s 3D structure^34^, which is fundamental to a tRNA’s stability^34^, recognition by aminoacyl synthetases^35^, and accommodation within the ribosomal A-site^36^. Additionally, pseudouridylation of the anticodon loop itself (U34,35, and 36) has been shown to directly impact amino acid decoding and stop codon readthrough^37–41^.

In humans, pseudouridine is deposited by 5 different well-conserved families of pseudouridine synthetase (PUS) enymes (TruA,B,D, RluA, and PUS10)^42^, and many of these PUS enzymes appear necessary for proper cellular development. For instance, mutations within PUS7^43^, as well as other PUS enzymes^44,45^, have been characterized in rare developmental and neurological diseases. Furthermore, initial molecular studies of PUS7 during embryogenesis and the induction of pluripotency show it indeed has a capacity to regulate gene expression at many levels including translation^46,47^. Importantly, these studies, and others in cancer^25^, found that PUS7 regulates gene expression through previously undescribed substrate RNAs or tRNA residues, suggesting PUS7’s activity is also dependent upon the time and place it is expressed.

Here, using Jurkat cells as a model of thymocyte development, we discover that the expression of PUS7 is regulated in normal cellular physiology through the activity of the developmentally-regulated RNA binding protein CELF2. Specifically, when CELF2 is induced it regulates the alternative polyadenylation of PUS7 mRNA, which in turn inhibits the translation of PUS7 protein. This alternative polyadenylation results in reciprocal expression of CELF2 and PUS7 across developmental programs in which CELF2 has been shown to be regulated, including early thymic and cardiac cells^48,49^. Importantly, we show this regulation of PUS7 by CELF2 enhances the translation elongation of a program of mRNAs in CELF2 depleted cells. These translational changes correlate with the abundance of codons cognate to tRNAs which exhibit PUS7-dependent changes in modification.^46^ Together, our data identify regulation of PUS7 by CELF2 as a previously unappreciated mechanism for controlling translation efficiency in a substrate-dependent manner.

## Results

### CELF2 regulates the translation of a cohort of genes

In previously published work using Jurkat cell stimulation as a model of thymocyte development, we have shown that CELF2 regulates the efficiency of hnRNP C mRNA translation elongation^50^. Specifically, efficient ribosome translocation across thnRNP C mRNA requires CELF2 expression, as revealed by polysome analysis. We previous demonstrated that in CELF2-depleted (shCELF2) Jurkat cells, mRNA encoding hnRNP C is enriched in high molecular weight (HMW) polysomal fractions relative to polysomes from CELF2-high conditions (wildtype cells stimulated with PMA, referred to here as WT)^50^. This difference was further exacerbated when cells were not treated with cycloheximide to imbolize the ribosomes^46^ consistent with reduced ribosome translocation and the observed loss of hnRNP C protein in CELF2-depleted cells^50^. Importantly, we found the untranslated regions (UTRs) of the hnRNP C mRNA were dispensible for this regulation, directly implicating the coding sequence in reducing ribosome translocation^50^.

To more closely investigate differential rates of translation elongation in response to CELF2 depletion, we moved to an elongation-specific form of polysome profiling also known as ribosomal run-off^51^. In brief, cells are treated with an initiation inhibitor homo-harringtonine (HHT) prior to harvesting, to stall ribosomes at translation initiation sites but permit elongating ribosomes to continue translation, ultimately running off the mRNA (**Fig 1A**). Following a period of run-off, cells are then treated with cycloheximide (CHX) to lock any remaining ribosomes in place prior to harvest. We found a run-off window of 8 minutes after HHT treatment was optimal in stimulated Jurkat cells to deplete the majority of polysomes (**Figs 1A; S1A**). Using this run-off method, we recapitulate our prior results, showing a dramatic enrichment of hnRNP C mRNA in the HMW polysomes of CELF2 depleted cells relative to wildtype (**Fig 1B**). We also confirmed our previous finding that CELF2 depletion does not globally reduce translation elongation, as the polysome traces show no gross difference between WT and CELF2 KD cells (**Fig S1B**). Additionally, mRNAs encoding genes which do not change their protein levels following CELF2 depletion, such as hnRNP L^50^, also show no difference in their polysomal distribution after run-off relative to WT (**Fig 1B**).

**Figure 1:**
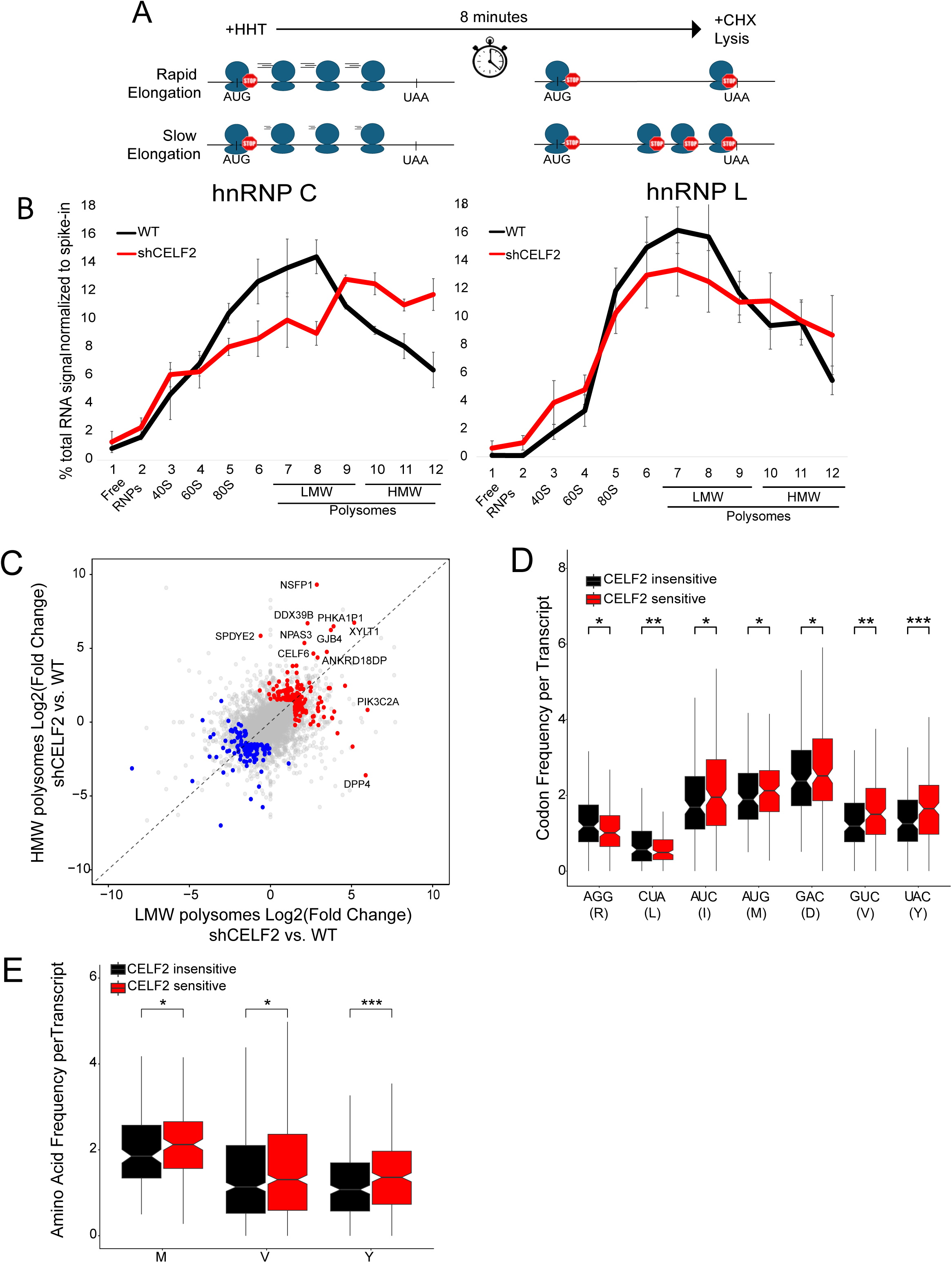
CELF2 regulates the translation of a cohort of messages. **A:** Schematic of ribosomal run-off experiment used throughout study. Lines are mRNA, Start and Stop codons are indicated, blue circles indicate ribosomes, stop signs indicate chemical trapping of ribosomes by homoharringtonin (HHT) or cycloheximide (CHX). See text for further description. **B:** RT-PCR quantifications of hnRNP C (left) or hnRNP L (right) mRNA signal across a polysome profile after ribosome run-off in PMA-stimulated wildtype (WT) and CELF2-depleted (shCELF2) cells. mRNA signal is normalized to a GFP spike-in control and expressed as a percentage of total profile signal. **C:** Scatter plot of Low versus High Molecular Weight polysomal Log2 Fold Change values from shCELF2 polysomes versus WT. Red and blue dots represent genes that are unenriched in the 80S monosome fraction but significantly enriched (red) or depleted (blue) in the polysomes. **D:** Boxplots depicting the frequency of a given codon across the coding sequence of CELF2 sensitive messages relative to a length matched CELF2-insensitive control set**. E:** Boxplots depicting the frequency of a given amino acid across the CDSs of CELF2 sensitive messages relative to a matched CELF2 insensitive control set.

Although translation is not globally perturbed in CELF2 depleted cells, we were nonetheless interested in discovering if CELF2 impacts the translation of a larger cohort of transcripts beyond hnRNP C. To identify transcripts that exhibit altered ribosome elongation upon depletion of CELF2, we sequenced mRNAs from monosomes, low molecular weight (LMW) polysomes, and high molecular weight (HMW) polysomes after run-off experiments in wildtype and CELF2-depleted cells. As we have found previously^50,52,53^, depletion of CELF2 has a broad impact on gene expression in Jurkat cells (**Fig S1C**). Therefore, to focus on genes that specifically exhibit altered elongation rather than expression or translation initiation, we first filtered for transcripts that are unchanged in the monosomal fractions (|Mono L2FC|<1) between CELF2 KD and WT cells (**Fig S1D**). Of these genes unchanged in monosome abundance, 188 are markedly enriched in the polysome fractions of CELF2 KD cells compared to WT (Log2(Fold Change) > 1.5) (**Fig 1C, S1D**). These 188 genes we consider CELF2-sensitive for translation elongation.

Codon usage analysis of the CELF2-sensitive mRNAs’ identifies several codons differentially enriched relative to a gene-length and expression matched set of comparitors (**Fig 1D**). Specificially, we found two codons less abundant and 5 codons more abundant in messages that exhibit reduced ribosome elongation in CELF2-depleted conditions (**Fig 1D**). Comparing the abundance of enriched codons with those that encode the same amino acid, indicates that the codon, rather than the cognate amino acid, drives the observed enrichment (**Fig 1E**). This indicates that the codon content, rather than amino acid content, of these messages is important for mediating sensitivity to CELF2.

### CELF2 indirectly regulates translation via mRNA codons

Having identified a cohort of genes that exhibit slower elongation in the absence of CELF2, we next sought to understand how CELF2 mediates this effect on translation. CELF1, a close family-member of CELF2, is well-known to negatively regulate co-translational mRNA decay via direct interactions with its targets^54,55^. CELF2, when misexpressed in cancer cells, has also been shown to act similarly to CELF1 and directly destabilize and/or inhibit mRNA translation^56^. Although we have shown previously in Jurkat cells that CELF2 is almost entirely restricted to the nuclear compartment^57^ we considered whether the small cytoplasmic pool of CELF2 regulates translation through direct binding to target mRNAs. Of note, while global codon enrichment analysis of our CELF2 sensitive genes revealed enrichment of some UG-containing codons, consistent with the binding specificity of CELF2^58^, this sequence enrichment is highly dependent on reading frame (**Fig 2A**). These data suggest the arrangement or abundance of the codons themselves is necessary for CELF2-mediated regulation, rather than reflecting a UG-rich mRNA that might bind directly to CELF2.

**Figure 2:**
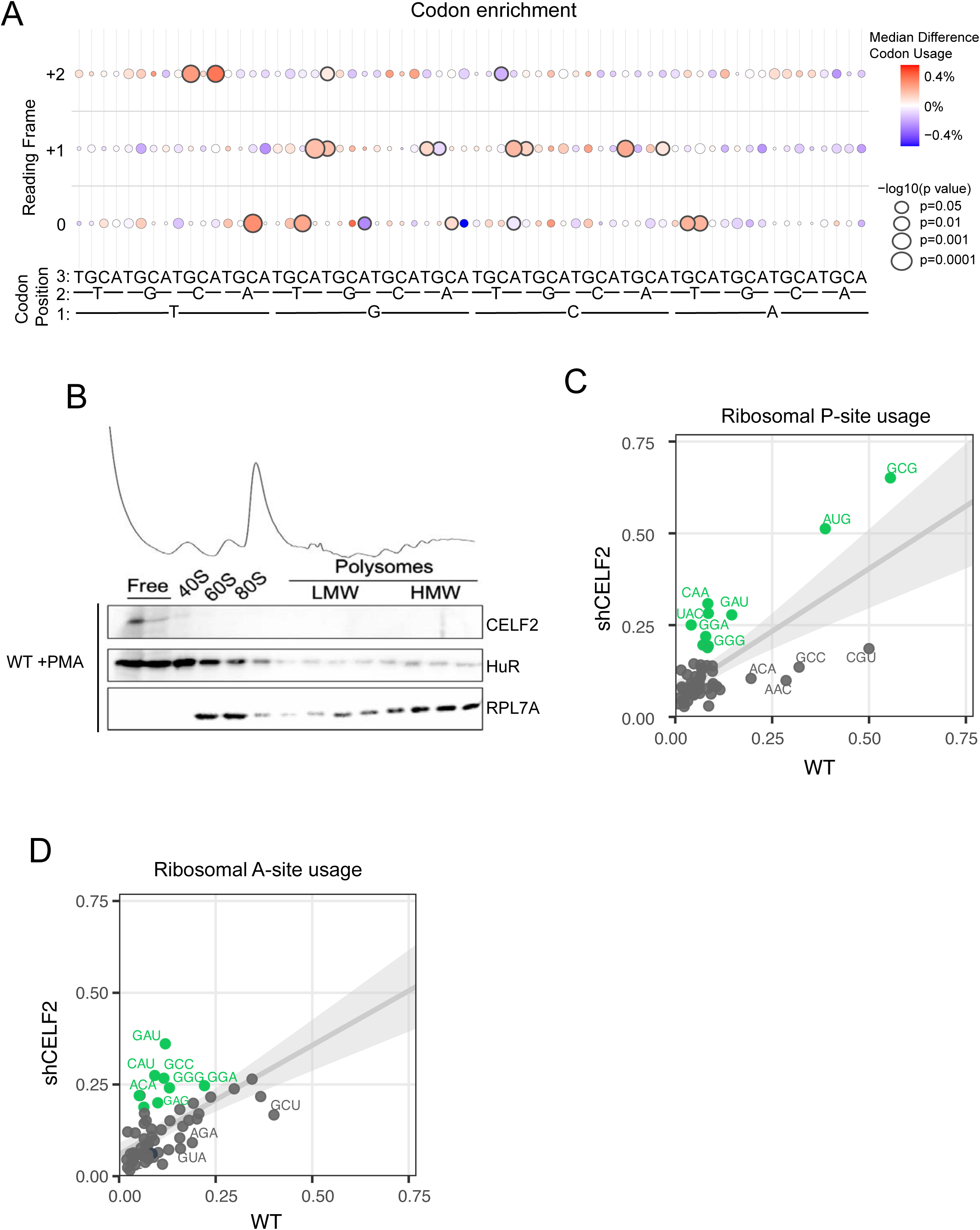
CELF2 indirectly regulates translation via mRNA codons. **A**: Dot matrix depicting differences in the median frequency of all 64 codons in the transcripts of CELF2-sensitive mRNAs versus the CELF2-insensitive set of comparators. The frequency analysis is plotted for all three reading frames (0 indicating the ORF). Dot color indicates the magnitude and direction of the difference in median frequency, dot size indicates the significance of the difference as calculated by Wilcoxon rank sum tests **B**: Immunoblot performed across the polysomal fractions derived from stimulated WT cells. HuR is a protein known to associate with polysomal mRNAs. RPL7A is a component of the 60S ribosome subunit. **C,D**: Scatter plot depicting the codon occupancy of the ribosome P-site (**C**) and A-site (**D**) as measured by Ribo-seq in CELF2-depleted (shCELF2) versus WT cells. Codons occupied more in shCELF2 conditions are highlighted in green. Start and stop codons are highlighted in blue and red respectively.

To further test whether CELF2 interacts with components of active translation, we blotted for CELF2 across polysome profiles from stimulated Jurkat cells. Though our blots capture known regulators of translation, namely HuR, sedimenting into the polysomal fractions, we found cytoplasmic CELF2 remains restricted to the free fractions, indicating it does not bind to translating mRNAs (**Fig 2B**). Recognizing that the low abundance of CELF2 in the cytoplasm might inhibit detection in the immunoblots, we repeated our polysomal immunoblots in cells ectopically expressing either a WT copy or cytoplasmically biased mutant copy of CELF2^59^ (**Fig S2A**). Even when overexpressed and biased toward the cytoplasm, we observe no CELF2 in the polysome fractions (**Fig S2B**), providing strong evidence that cytoplasmic CELF2 does not bind to translating ribosomes or mRNAs in Jurkat cells.

We next sought to further investigate the local sequence context that may be causing ribosomal slowing by performing Ribo-seq^60^ after run-off in WT and CELF2 KD cells^61^(**Fig S2C,D**). We performed the codon usage analysis of the ribo-seq reads in WT and CELF2KD cells restricted to the transcripts encoding any CELF2-sensitive genes as defined by our polysomal mRNA-seq (**Fig 2C,D**). The Ribo-seq data corroborate aspects of the global codon enrichment analysis, specifically UAC (Tyrosine) codons are enriched in ribosomal reads in addition to being more abundant within CELF2 sensitive translating messages (**Fig 2C,D**). We also observe enrichment of codons for Aspartate (GAU), Glutamate (GAG), Glycine (GGG, GGA), and Alanine (GCC) enriched in the P and/or A site of ribosomes enriched in CELF2 depleted conditions, suggesting slower transit of ribosomes over these sequences (**Fig 2C,D**). Again, these enrichments are specific for particular codons rather than the corresponding amino acid, as alternative codons for these same amino acids are not enriched (**Fig S2E**). Together the data in Figures 1 and 2 suggest specific tRNAs, cognate to specific codons, may be determinants of the slower elongation observed for select mRNAs in CELF2 depleted conditions.

### CELF2 controls ribosome translocation via regulating PUS7’s tRNA modifying activity

Given the lack of evidence for a direct interaction of CELF2 with translating mRNAs, and the data highlighting specific codons, we next investigated potential indirect mechanisms of translation regulation via CELF2’s predominant nuclear functions in pre-mRNA processing, specifically with regards to tRNA biogenesis or function. Our previously published RNA-seq data show a large cohort of about 1000 genes (1016) whose alternative splicing or polyadenylation are regulated by nuclear CELF2^53,61–63^. Among these genes that were predicted to be alternatively processed by CELF2, we identified 57 genes associated with translation, according to their KEGG pathway annotations, of which 10 are related to tRNA processing, charging or decoding (**Fig 3A, S3A**). Of these translation- or tRNA-related genes which we investigated further, the most striking change in protein we observed upon depletion of CELF2 was for PUS7, an enzyme that deposits pseudouridines on mRNA and tRNAs (**Fig 3B**). Indeed, while PUS7 mRNA is low and its protein is virtually undetectable by immunoblot in PMA-stimulated WT cells in which CELF2 expression is high, depletion of CELF2 results in a dramatic increase in PUS7 protein as well as RNA (**Fig 3B, Fig S3B**).

**Figure 3:**
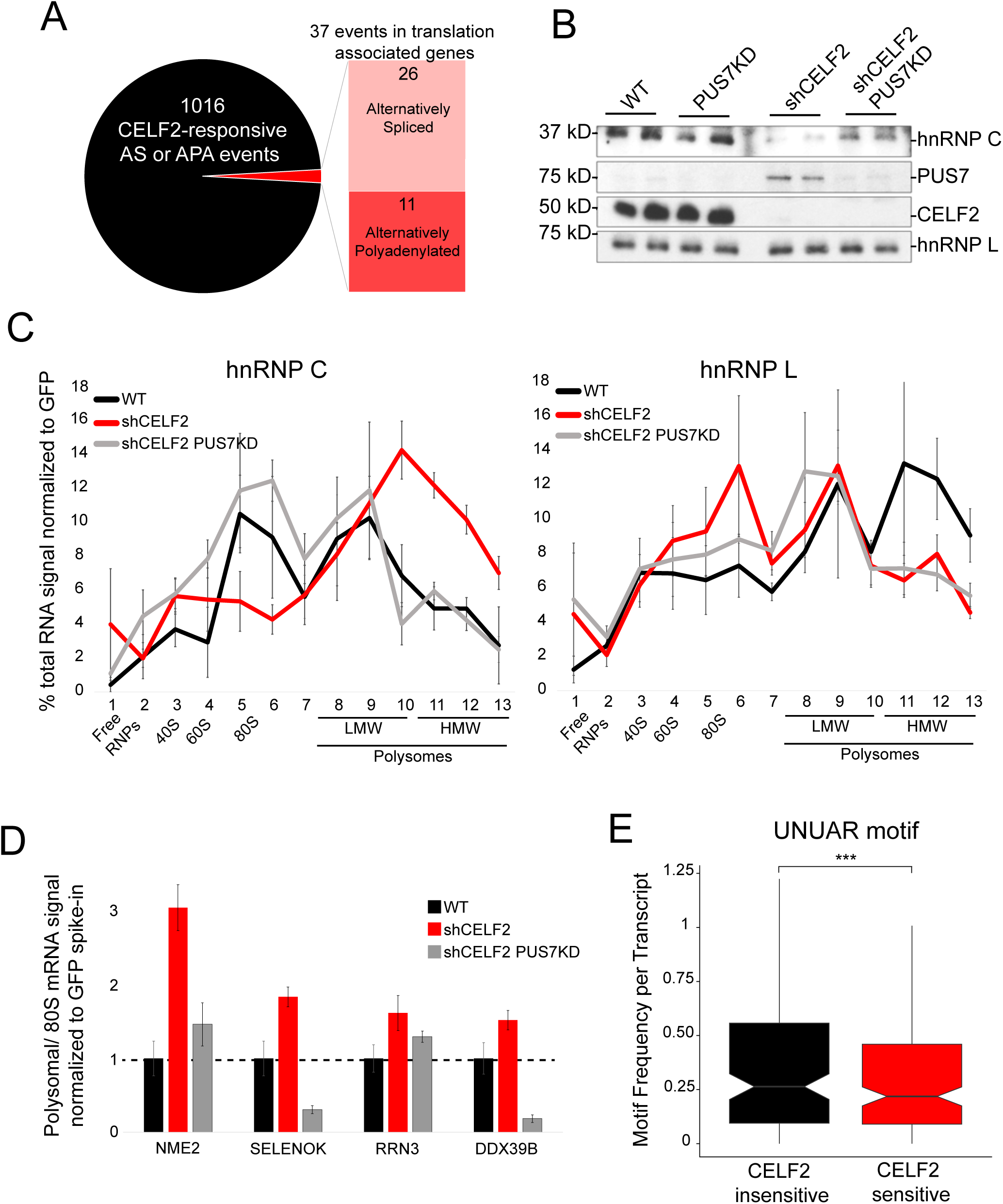
CELF2 controls ribosome translocation via regulating PUS7’s tRNA modifying activity. **A**: Pie chart and segmented bar diagram summarizing the number of CELF2-dependent RNA processing events observed in PMA stimulated Jurkat cells from previous studies^61–63^, and the proportion which are associated with translation. Complete data found in Supplementary table 2. **B:** Immunoblot for CELF2, hnRNPC, PUS7, and hnRNPL following PMA-stimulation, treatment with siRNAs to PUS7 (PUS7KD), shRNA to CELF2 (shCELF2), or both. **C**: RT-PCR quantifications of mRNA signal across a polysome profileafter ribosome run-off, as in Figure 1, in PMA-stimulated WT, shCELF2, and shCELF2 PUS7KD cells. mRNA signal is normalized to a GFP spike-in control and expressed as a percentage of total profile signal. **D**: Bar plot summarizing polysomal RT-PCR validations of CELF2-sensitive mRNAs in stimulated WT, shCELF2, and shCELF2 PUS7KD conditions. mRNA signal is normalized to a GFP spike in and then represented as the ratio of polysomal mRNA signal to signal in the 80S monosome fraction of the same profile. **E**: Box plots depicting the median frequency at which the UNUAR motif was observed within in the coding sequences of CELF2-sensitive mRNAs versus CELF2-insensitive comparitors.

We next asked if the increase in PUS7 upon depletion of CELF2 was involved in the reduced translation elongation we observe on hnRNP C and other mRNAs. We therefore repeated the ribosomal run-off with WT cells, CELF2-depleted cells, and cells simultaneously depleted of both CELF2 and PUS7 (shCELF2, PUS7 KD). Strikingly, we found that depletion of PUS7 along with CELF2 rescued the polysomal distribution of the hnRNP C mRNA back to that of WT (**Fig 3C**) and also rescues protein abundance of hnRNP C by Immunoblot (**Fig 3B**). Moreover, depletion of PUS7 specifically alters translation of CELF2-sensitive genes as we observe no change in the polysomal distribution or protein levels of the CELF2-insensitive gene hnRNP L upon depletion of PUS7 (**Fig 3C**), but do restore the HMW/monosome distribution of all of the CELF2-senstive genes tested (**Fig 3D**).

PUS7 induces pseudouridylation of the central U within UN<u>U</u>AR sequences in both mRNAs and tRNAs^64,65^ and previous work has shown that pseudouridylation of either mRNAs and tRNAs can reduce translation^66,67^. A global motif enrichment analysis revealed no enrichment of UNUAR motifs within the coding sequence of CELF2-sensitive mRNAs compared to a comparison set of length-normalized mRNAs (**Fig 3E**). By contrast, multiple codons cognate to PUS7 modified tRNAs^68^ are amongst those enriched under ribosomal footprints in CELF2 KD relative to WT cells (**Fig 2C,D; S3C**). For example, codons GGG, GGA and GAU were found in both the P-and A-site of ribosomes enriched in CELF2 KD cells (**Fig 2C,D**). The tRNAs that decode these codons (Gly-CCC, Gly-UCC and Asp-GUC) have all been shown to have PUS7-dependent peusdouridines at position U13 in their D loop^68^, a region involved in recognition by aminoacyl synthetases. PUS7 also modifies U13 of tRNA-Glu-CUC^68^, which decodes GAG, enriched in the A site of CELF2-sensitive ribosomes; while the tyrosine codon UAC, decoded by a tRNA modified by PUS7 in the anticodon loop (Tyr-GUA)^68^ is enriched in the P site of CELF2-sensitive ribosomes. Our findings suggest tRNAs, rather than mRNAs, are likely the functionally relevant target of PUS7 pseudouridylation contributing to the slower translation elongation we observe upon CELF2 depletion and PUS7 overexpression.

### Aberrant PUS7 expression during stimulation induces widespread changes in tRNA pseudouridine

To gain an unbiased view of how expression of CELF2 and PUS7 influence pseudouridylation of tRNAs specifically in our system, we used nanopore direct tRNA sequencing^69^ (DRS) isolated from unstimulated and stimulated WT cells, stimulated CELF2-depleted (shCELF2) cells, and stimulated CELF2/PUS7-double depleted (shCELF2; PUS7 KD) cells (**Fig S4A**). The unique charge and shape of RNA modifications, relative to their canonical nucleotide derivatives, induces basecalling errors when tRNA molecules are read by nanopore. Downstream read-mapping programs leverage existing information about endogenous tRNA modifications, as well as training data from synthetic modified tRNA controls, to infer RNA modifications by the rate of basecalling errors (see Methods).

Due to low sequence coverage in our samples we detect little or no data on some widely documented sites of PUS7-dependent pseudouridylation, such as U13 on tRNAs for glutamine, glutamate, proline and the anticodon loop of tRNA-Tyr-GUA. Nevertheless, upon depletion of PUS7 we observe reduced modification of several tRNA positions, including positions 54 and/or 55 of tRNA-Cys-GCA, tRNA-Lys-UUU and tRNA-Arg-CCG, as well as an additional site within tRNA-Lys-UUU (U27) and tRNA-Arg-CCG (U39) and U35 in tRNA-Glu-CUC (**Fig 4A, Fig S4**).

**Figure 4:**
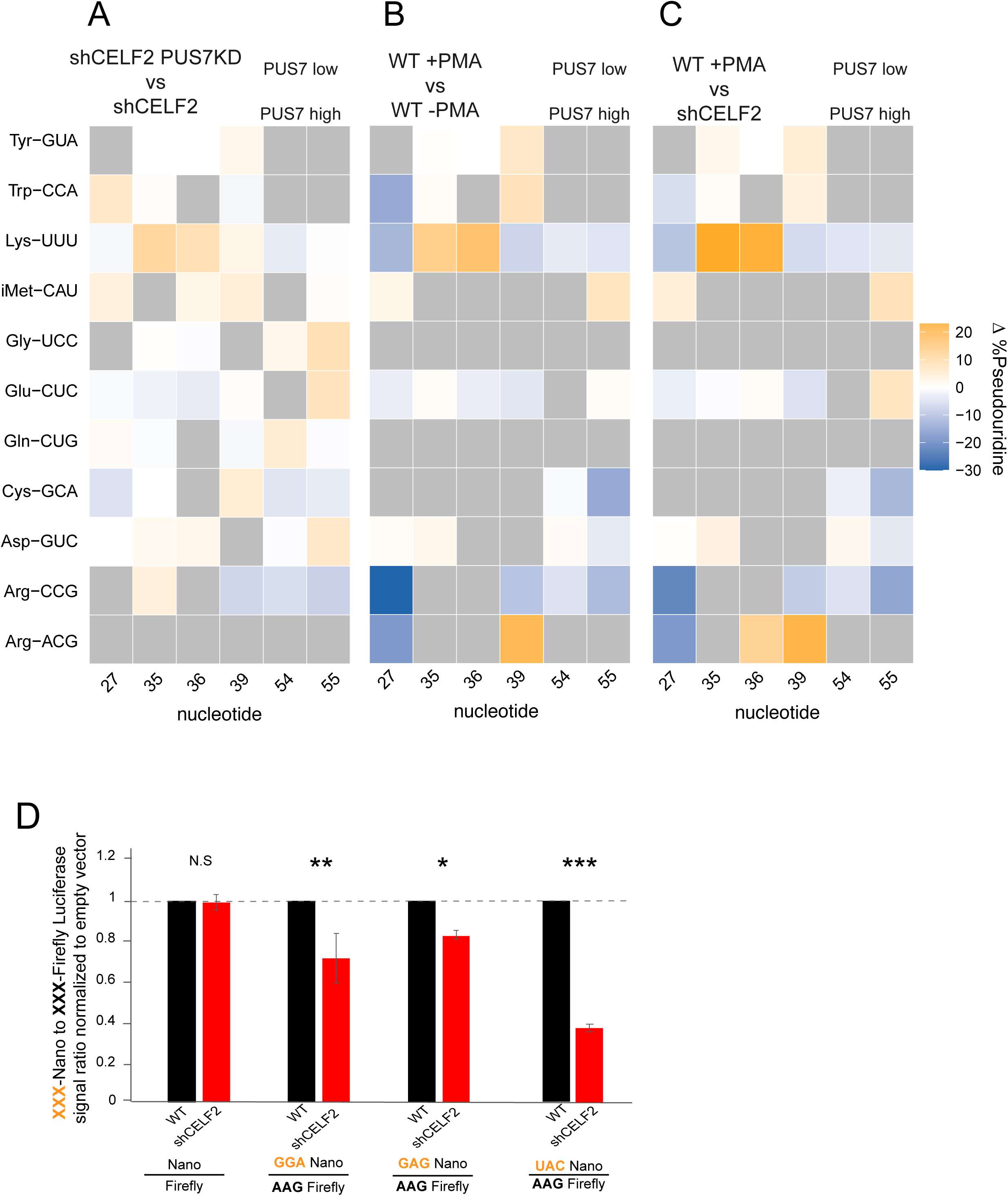
Aberrant PUS7 expression during stimulation induces widespread changes in tRNA pseudouridine. **A-C**: Heatmaps of the change in U-to-C mismatch rates, indicative of pseudouridine, in nanopore sequencing reads, comparing tRNAs derived from (**A**) PMA-stimulated shCELF2 PUS7KD double knockdown cells versus shCELF2 single knockdown, (**B**) PMA-stimulated versus unstimulated WT cells, and (**C**) WT cells versus shCELF2 knockdown stimulated cells. In all cases the comparisons represent PUS7-low versus PUS7-high conditions. The x-axis shows which nucleotide position is being compared between conditions and the y-axis shows the tRNA species which the modified site was mapped to. Grey cells represent insufficient data to make a comparison. **D**: Barplot showing the ratio of Nano luciferase to Firefly Luciferase signal in stimulated WT and shCELF2 knockdown cells. Predicted CELF2/PUS7-reliant codons are integrated into the Nano Luciferase N-terminus, and control motif cloned into the Firefly luciferase N-terminus as written on the x-axis. Signal is normalized to empty vector. Significance values as calculated by a student’s two-tailed t test are plotted above their comparisons.

Conversely, PUS7 depletion leads to increases in mismatches at U35 and/or 36 in tRNA-Lys-UUU and tRNA-Asp-GUC, U39 of tRNA-Tyr-GUA and U55 in tRNA-Glu-CUC. Importantly, all of these changes are mirrored upon stimulation of WT cells, which also decreases PUS7 expression, or comparison of WT cells (PUS7 low) versus CELF2 depletion (shCELF, PUS7 high) (**Fig 4B, C, Fig S4**). Of note, several of the PUS7-dependent mismatches we detect have recently been reported in another study of PUS7-dependent modifications^70^, such as decreased modification of U54/55 in tRNA-Cys-GCA and U27 in tRNA-Lys-UUU and increased modification of U39 in tRNA-Tyr-GUA and U35/36 in tRNA-Lys-UUU upon depletion of PUS7. Increases in pseudouridylation at off-target positions upon depletion of PUS7 are not unexpected given competition and cross-talk between PUS enzymes, as described elsewhere^62,70^.

Importantly, several of the tRNAs in which we observe PUS7- and CELF2-dependent changes in modifications, decode codons that are enriched in the A or P site of ribosomes from CELF2-low/PUS7-high conditions. Examples include tRNA-Asp-GUC which decodes GAU, tRNA-Glu-CUC which decodes GAG and tRNA-Tyr-GUA which decodes UAC. Our sequencing data also indicates PUS7-dependent modifications of tRNA-Arg-CCG which decodes CGG and tRNA-Lys-UUU which decodes AAA^24^. To test whether repetition of any of these codons cognate to PUS7-affected tRNAs are sufficient to inihibit translation in CELF2KD cells relative to WT, we leveraged an established dual luciferase codon reporter system^71^. The reporters are deisgned by cloning 6 repeats of a CELF2-sensitive codon at the N-terminus of nano luciferase. Transfection and translation efficiency is controlled by expression of firefly luciferase that is preceded by 6 repeats of a CELF2-insensitive codon. Although depletion of CELF2 yielded no change in luciferase signal ratios in a control vector with no codon repeats, inclusion of 6 repeats of the Glutamine GAG, Glycine GGA, or Tyrosine UAC codon are sufficient to decrease luciferase signal in CELF2 KD cells (**Fig 4D**). Together our data indicate that a change in pseudouriylation of specific tRNAs alter the decoding rate and ribosome translocation over certain codons, perhaps by altering tRNA structure, abundance or charging (see Discussion).

### CELF2 regulates PUS7 expression via alternative polyadenylation

We next sought to understand the nature of PUS7 regulation by CELF2. Our previous RNA-Seq data predicts CELF2-regulates polyadenylation of PUS7 mRNA (**Fig 3A**)^63^, such that the PUS7 3’UTR short when CELF2 levels are high, and is lengthened upon CELF2 depletion. Polyadenylation occurs at a AAUAAA sequence and is promoted by an upstream UGUA element^72^. In previous work we have shown that the binding of CELF2 near or overlapping a UGUA enhancer sequence represses binding by the polyadenylation machinery and favors use of competing polyadenylation sites^63^. Consistently, previous CLIP studies of CELF2 binding in Jurkat cells^62^ identified CELF2 association with a consensus CELF2-binding sequence located four nucleotides upstream of the UGUA of the distal PUS7 polyA site (**Fig S5A**). This binding of CELF2 indicates that CELF2 represses the distal PAS site within PUS7 mRNA to favor 3’UTR shortening, through the steric blocking mechanism we have previously demonstrated^63^.

We first sought to validate that the PUS7 pre-mRNA is alternatively processed in response to changing CELF2 levels by measuring the poly-A site (PAS) usage on the PUS7 mRNA by 3’-RACE (**Fig 5A**). Indeed, the PUS7 3’-UTR is dramatically shortened in response to Jurkat cell stimulation with the phorbol ester PMA, reducing usage of the distal cleavage and polyadenylation site (distalPAS or dPAS), and increasing useage of the PAS site more proximal to the translation termination codon (pPAS). Moreover, this stimulation-induced shortening of the PUS7 3’-UTR is abolished by depleting stimulated cells of CELF2 (**Fig 5A**). In each case, shortening of the 3’ UTR (i.e. decrease in dPAS usage) correlates with a decrease in PUS7 protein abundance, while an increase in dPAS use correlates with increased PUS7 protein (**Fig 5B**). In addition, ectopic overexpression of CELF2 is sufficient to reduce use of the distal PAS site (**Fig 5C**), and reduce PUS7 protein (**Fig 5D**). In sum, these data biochemically confirm that CELF2 is necessary and sufficient to alternatively polyadenylate (APA) PUS7, and this APA event correlates with changes in PUS7 protein levels.

**Figure 5:**
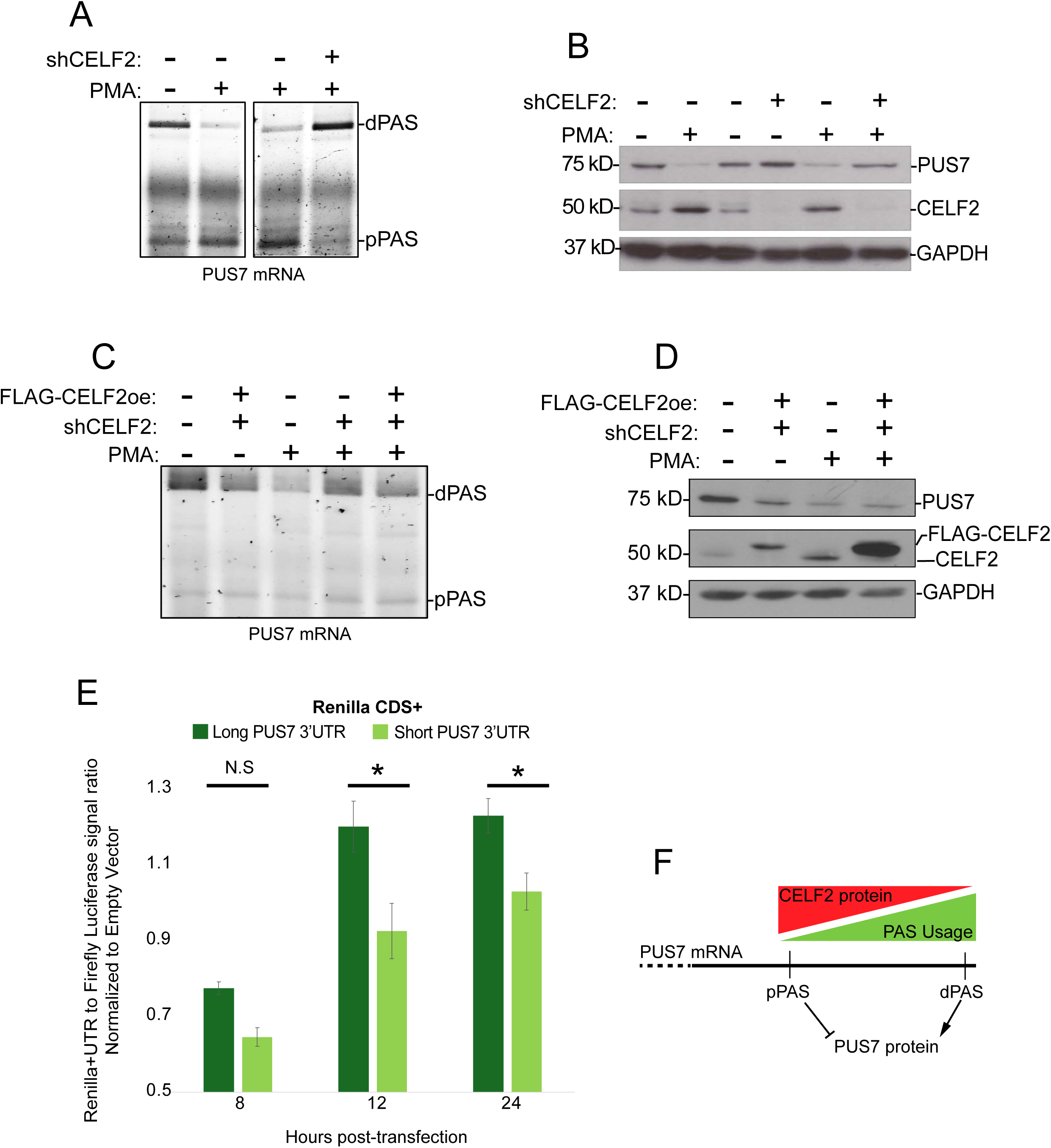
CELF2 regulates PUS7 expression via alternative polyadenylation. **A**: 3’RACE gel characterizing the levels of PUS7 mRNA with long or short 3’-UTRs in unstimulated or stimulated WT cells and stimulated cells with or without CELF2. **B**: Immunoblot for CELF2, PUS7 and GAPDH (as a loading control), in unstimulated or PMA-stimulated WT cells and CELF2-depleted (shCELF2) cells. **C**: 3’RACE gel characterizing the levels of PUS7 mRNA with long or short 3’-UTRs in unstimulated or stimulated WT cells, stimulated cells with or without CELF2 depletion (shCELF2), or unstimulated or stimulated cells overexpressing a FLAG-tagged copy of CELF2. **D**: Immunoblot for PUS7, CELF2, and GAPDH in unstimulated and stimulated WT and FLAG-CELF2 overexpression cells. **E**: Barplot showing the ratio of Renilla luciferase to Firefly Luciferase signal in HEK293T cells at 8, 12, and 34 hours after transfection the color of the bar indicates which PUS7 UTR isoform was cloned downstream of Renilla. Signal is normalized to the levels of the empty vector. Significance values as calculated by a student’s two-tailed t test are plotted above their comparisons.

Changes in 3’ UTR identity commonly influence gene expression through the inclusion or exclusion of regulatory sequences which alter an mRNA’s stability or translation^63,70,73^. Consistently, we find a 4-fold increase in PUS7 mRNA when CELF2 is depleted from stimulated cells and PUS7 protein increases (**Fig S3B, 5B**). In addition, we find that PUS7 mRNA is preferentially abundant in polysomes when CELF2 is depleted, indicating increased translation of the longer 3’ UTR isoform (**Fig S5B**). Although these data suggest increased PUS7 mRNA stability and translation when the distal PAS site is used, we wanted to determine if the longer 3’-UTR of the PUS7 mRNA, present in low CELF2 conditions, is sufficient to confer an increase in PUS7 protein expression. To do this, we cloned either the long or the short 3’-UTRs downstream of a firefly luciferase and measured firefly signal relative to the renilla control in resting and stimulated cells. Indeed, the PUS7 long 3’-UTR shows increased expression relative to its short 3’-UTR counterpart (**Fig 5E**). In sum these data show that CELF2 driven APA of the PUS7 transcript drives its differential expression through modulating PUS7 translation.

### The CELF2/PUS7 regulatory axis is conserved across tissues

Finally, given the clear reciprocal relationship of CELF2 and PUS7 in Jurkat cells, and its functional relevance in translation control, we wanted to know if regulation of PUS7 by CELF2 is observed under physiologic conditions. CELF2 has been widely demonstrated to be a developmentally regulated RNA binding protein in muscle^48,55,61,74^, neurons^59^ and thymocytes^75^. The regulation of CELF2 upon PMA stimulation of Jurkat cells models regulation observed in the pre-T cell receptor induced transition from CD4/CD8 double negative (DN) to double positive (DP) thymocytes. Notably, we also observe a shift in PUS7 mRNA coincident with the increase in CELF2 comparing transcriptomic data from mouse DN and DP cells, such that PUS7 mRNA is essentially undetectable in DP cells (**Fig 6A**). A similar anticorrelation between CELF2 and PUS7 mRNA expression is observed in the differentiation trajectory from human iPSCs to cardiomyocytes (**Fig 6B**). Strikingly, in iPSCs differentiated to cardiomyocytes, we also observe an exceptionally similar APA and protein expression pattern to what we have described in Jurkat cells(**Fig 6C,D**). Thus the CELF2-PUS7 regulatory axis is observed across tissues and species, and represents a novel and biologically relevant example of an RBP regulating the expression of an RNA modifying enzyme to more broadly tune protein synthesis during cell development.

**Figure 6:**
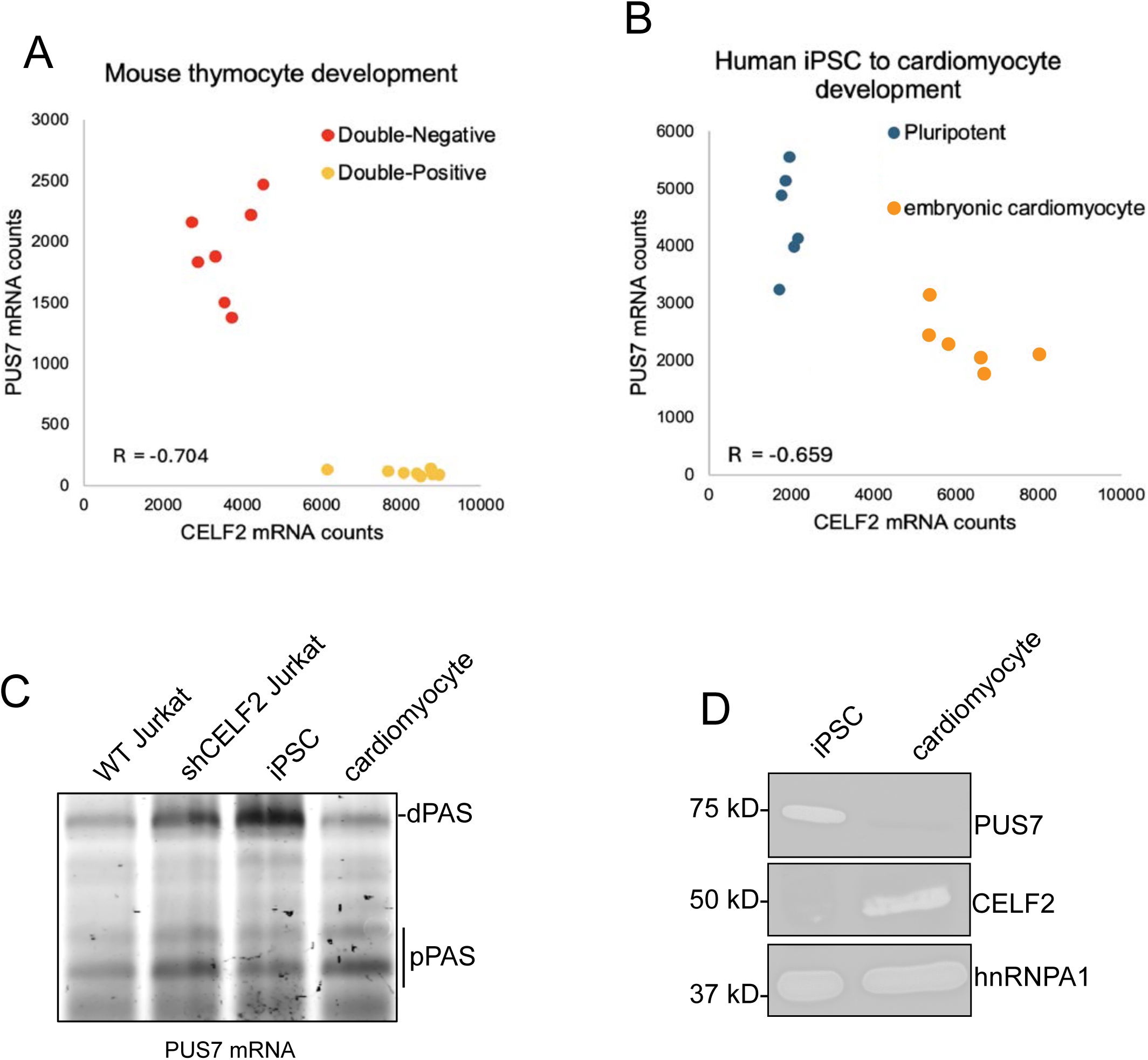
The CELF2/PUS7 regulatory axis is conserved across tissues and species. **A,B:** Scatter plots of CELF2 and PUS7 mRNA counts found in publicly available sequencing data from developing mouse thymocytes (**A** GSE267918) and human iPCSs differentiated to cardiomyocytes (**B** GSE144008). Color indicates developmental stage which the RNA was sequenced from. Pearson correlation was calculated in excel and listed in the bottom left corner of each scatter plot. **C:** 3’RACE gel characterizing the levels of PUS7 mRNA with long or short 3’-UTRs in stimulated WT cells, stimulated cells without CELF2, human iPSCs, or iPSCs differentiated to cardiomyocytes. **D:** Immunoblot for CELF2, PUS7, and hnRNP A1 in human iPSCs and iPSCs differentiated to cardiomyocytes.

## Discussion

In this study we show that CELF2 indirectly regulates the translation of a subset of messages when it is induced in Jurkat cells. This cohort of genes is not specifically enriched for a common biological function base on GO enrichment analysis, nevertheless, we note that many of the CELF2-sensitive mRNAs are related to immune function and RNA regulation, including immune signaling genes (ISG15, IL12A), components of the RNA degradation machinery (AGO3, CNOT3), and other RNA processing factors (RBM20, CELF6, DDX39B). The latter case is of particular interest, as it expands the network of RBPs cross-regulated by CELF2, in a manner similar to what we have shown for hnRNP C^50^.

Mechanistically, we find that CELF2-sensitive messages are enriched for particular codons, the majority of which are cognate to tRNAs that are targets of PUS7 pseudouridylation activity. Importantly, we observe altered pseudouridylation in these tRNAs upon experimental (i.e. targeted knock-down) or physiologic (PMA stimulation) conditions in which CELF2 and PUS7 expression is altered. In addition, reporter assays demonstrate that at least some of the codons enriched in CELF2-sensitive mRNAs are sufficient to confer CELF2-sensitive translation. Moreover, loss of PUS7 induction upon CELF2-depletion is sufficient to abrogate changes in translation, indicating that the increase in PUS7 upon CELF2-depletion is necessary for the effect of CELF2 on translation. Nevertheless, we note that CELF2 is predicted to regulate the RNA processing of 56 additional translation associated genes. Therefore we cannot rule out that some of these other CELF2-regulated translation factors may also contribute to the overall tuning of translation. In example, the Tyr-tRNA-GUA contains an intron which is spliced by the TSEN complex in humans^76^, and one such member of the TSEN complex, TSEN2, is predicted to be alternatively polyadenylated by CELF2 in our data, although we have not been able to detect any impact of CELF2 on TSEN2 protein abundance.

Our mechanistic investigation of PUS7 APA by CELF2 mirrors our previous research defining CELF2’s role in regulating choice between competing polyadenylation sites, and further underscores the physiologically relevant consequence of CELF2-regulated APA. Moreover, post-transcriptional regulation of PUS7 expression has not yet been described in any system, thus making this APA event a critical step forward in our understading of PUS7 regulation. Intriguingly, while our polysome and UTR reporter experiments show that PUS7 expression is controlled at least in part by differential translation, we also observe a change in the abundance of PUS7 mRNA correlated with differential APA. Prior research has shown PUS7 is a transcriptional target of MYC^77^ which is also expressed in Jurkat cells. MYC expression is induced through the NF-KB pathway, which is regulated by CELF2 through alternative splicing of the TRAF3 mRNA^78^. Thus, it remains possible that CELF2 may regulate the transcription of PUS7 throught this feedback loop, in addition to direct regulation of APA.

We note that our tRNA sequencing revealed that the majority of pseudouridine sites which change the most between PUS7-high and -low conditions are targets of other PUS enzymes. For instance, in the Arg-CCG tRNA we observed changes in modification levels at ψ27 (PUS1 target^68^), ψ39 (PUS3 target^68^), ψ54 (PUS10 target^68^) and ψ55 (PUS10 & TRUB1^68^) across all conditions. The degree to which these modification were lost or gained correlated with PUS7 levels, and we detect no regulation by CELF2 of any PUS family members other than PUS7. We speculate that even when lowly expressed, PUS7 may have sufficient activity to modify its high-affinity sites, but when overexpressed, such as observed in CELF2-depleted conditions, PUS7 may have off-target activity and modify residues normally modified by other PUS enzymes,. Alternatively, highly expressed PUS7 may more readily compete with other PUS enzymes for access to tRNAs, consistent with previous demonstration of competition between PUS enzymes^70^.

The extact mechanism by which PUS7 overexpression alters tRNA modification, and how this suppresses translation of particular codons remains to be determined. However, the phenomena of PUS7 overexpression suppressing translation is consistent with previous findings in cancer, specifically in glioblastoma.

## Methods

### Cell culture

JSL1 Jurkat cells were grown in RPMI 1640 (Corning; 10-040-CM) supplemented with 5% heat-inactivated FCS (Gibco; A52567–01) as described previously^79^. Direct knockdown of CELF2 was done for 72 hours for all experiments as described previously^53^ using sequences directed to the CELF2 coding sequences and induced by the addition of 1µg/ml Doxycycline in DMSO. Ectopic expression of cDNA CELF2-WT and CELF2::R493HP507L mutants was achieved as described previously^52^. Stimulation of cells was done by the addition of 20ng/ml PMA (Abcam) for 48 hours preceding collection. HEK293T cells were grown in DMEM (Gibco) supplemented with 10% FCS.

### Antisense Morpholino transfections

Either 10 µL of 1nM/1 µL non-targeting antisense Morpholino, or 10 µL of 1nM/1 µL antisense morpholino against the PUS7 translation start site were electroporated into 10*10^6^ Jurkat cells in 400µL of RPMI. Cells recovered for 12 hrs in RPMI supplemented with 10% heat-inactivated FCS as well as Doxycycline to induce CELF2 KD before stimulating cells with PMA for 48 hrs.

### Lysate preparation for SDS-PAGE gels and Western blots

Jurkat cells were pelleted and washed in PBS before lysis with RIPA buffer (25 mM Tris-HCl, pH 7.6, 150 mM NaCl, 1% NP-40, 1% sodium deoxycholate, 0.1% SDS). Crude lysate was then incubated on ice for five minutes with periodic mixing and then centrifuged (max speed;4C; 5mins) before collecting the supernatant. The protein concentration of the supernatant was determined by measuring the absorbance at 595 nm of the lysate in Protein assay dye (BioRad). 1-15µg lysates were run on a 10% 37.5:1 bis-acrylamide SDS gel, followed by semi-dry transfer to PVDF membrane (EMD Millipore IPVH00010) using transfer buffer following the manufacturer’s protocol with SDS (48 mM Tris, 39 mM glycine, 20% methanol, 0.0375% SDS) either at 4°C overnight in a tank transfer system (30 V constant, 16h, Bio-Rad) or at room temperature using a semidry blotting apparatus (Fisherbrand). Blots were blocked in 5% Bovine Serum Albumin dissolved in Tris-Buffered Saline 150mM NaCl with 0.1% Tween-20. this solution was also used to dilute antibodies (see below). Blots were washed (10 minutes; 3 times) in Tris-Buffered Saline 400mM Nacl with 0.1% Tween-20. Blots were then imaged using ECL reagent (Amersham) and ECL hyperfilm (Amersham) (exposure times vary depending on lysate input, protein target, and antibody).

Primary antibodies: 1:2000 Mouse anti-CELF2 (University of Florida Hybridoma center). 1:10000 Rabbit anti-PUS7 (Bethyl Laboratories; A305-146A), 1:1000 rabbit anti-GAPDH (Cell Signaling, 2118), 1:2000 mouse anti-hnRNP C antibodies were a gift from the Dreyfuss lab, 1:20000 mouse anti-hnRNP L (abcam ab6106), 1:1000 mouse anti-hnRNP A1 (abcam ab5832), 1:1000 rabbit anti-LMNB1 (Abcam, ab133741), 1:500 rabbit anti-HuR (Santa Cruz Biotechnology sc-5261), 1:1000 rabbit anti-RPL7A antibodies were a gift from Dr. Natoya Peart. Secondary Antibodies: 1:3000 Anti-rabbit IgG, HRP-linked Antibody (Cell signaling technologies), 1:5000 Anti-Mouse IgG, HRP-linked Antibody (cell signaling technologies).

### Polysome Profiles (Ribosome run-off/ non run-off)

15% and 60% w/v Sucrose solutions were prepared in 1M KCl, 50mM MgCl_2_, 100mM HEPES pH 7.4 and filter sterilized before use. 45% sucrose solutions were prepared by dilution of 60% sucrose into in 1M KCl, 50mM MgCl_2_, 100mM HEPES pH 7.4. To prepare gradients 14ml ultraclear centrifuge tubes (Beckman Coulter; C14294) were first filled about halfway with 15% sucrose using a 14 gauge dispensing needle fitted to a sterile 10ml syringe, followed by an equal volume of 45% sucrose dispensed beneath the first layer, an finally a cushion of ∼500µL 60% sucrose at the bottom. Tubes were then capped and loaded onto a magnetic spinning table (BioComp) running the 15-45% sucrose 1-step gradient protocol.

Following 72 hours of doxycycline treatment and 48 hours of PMA treatments (see Cell culture, CELF2 KD and stimulation section), ribosomes were run off via the addition of 2µg/ml HomoHarringtonine (Abcam) followed by incubation at 37C for 8 minutes. Cells then were treated with 100 µg/ml cycloheximide (Sigma-Aldrich), and immediately pelleted (300G;4C;5mins) and washed in ice cold PBS + 100 µg/mL cycloheximide. Cells were lysed in a polysomal lysis buffer (1M KCl, 50mM MgCl_2_, 100mM HEPES pH 7.4, 0.5% NP-40, 1x c0mplete mini protease inhibitor EDTA-free (Roche), 1x RNAse Out RNAse inhibitor (Invitrogen), and incubated on ice for 5 minutes before crude fractionation (max speed;4C;5mins) and supernatant collection. The RNA concentration in the lysate was determined by its absorbance at 260nM on a nanodrop (Thermo Fischer). Lysates were then normalized to the same concentration using excess lysis buffer before loading equal volumes onto sucrose gradients. Gradients were then ultracentrifuged at (37.3K RPM;4C;2hrs,5 mins) in a SW40Ti swinging bucket rotor. Polysome traces were generated by measuring the absorbance at 260nM across this profile (BioComp) using a fractionator and TRIAX UV reader (BioComp).

All preparation and run conditions were the same for polysome profiles run from non-run-off conditions save for the difference in treatment immediately before harvesting. Cells were instead treated with 100 µg/ml Cycloheximide (5 minutes, 37C) before continuing with the harvesting as described in this section.

### RNA and protein extraction from polysome profiles

Prior to RNA extraction from polysome fractions, 50 pg of in-vitro transcribed GFP RNA was spiked into each fraction followed by RNA extraction of 250µL of each fraction using the Trizol-LS protocol (Thermo). RNAs were ethanol precipitated from the aqueous phase. Protein was precipitated using Trichloroacetic acid (TCA) (Thermo Scientific Chemicals) and Deoxycholate (DOC) (Thermo scientific chemicals). Sucrose from each profile fraction was diluted in an equal volume of water before the addition of ½ a volume of 100% (TCA) with 4mg/ml Deoxycholic acid (DOC). Samples were incubated on ice for 20 minutes and then centrifuged (max speed; 4C;10 minutes) to collect protein precipitate, followed by washing in an excess of acetone. Pellets were then resuspended in Lamelli buffer with BME and boiled before western blotting.

### RT-PCR

Low-cycle reverse transcription (RT)-PCR was performed according to standard methods previously described ^80^. Following RNA extraction (see RNA extraction section) RNA was reverse transcribed using Human immunodeficiency Virus-Reverse transcriptase, using an input of 2µL polysomal RNA, GFP reverse primer, and gene-specific reverse primers. PCR reactions were performed using ^32^P-labeled primers and were run on 5M Urea 5% poly-acrylamide gels. ^32^P-labeled product bands were detected and quantified by densitometry using an Amersham Typhoon Phosphorimager (Cytiva) and Image J software. The mRNA signal was divided by the GFP spike-in signal from the same lane.

### qPCR

qPCR was done as described in^81^. In brief, 1µg of input RNA was reverse transcribed with HIV-RT and oligo-dT. cDNA was diluted 1:10 and used for SYBR-based quantitative (q)PCR (PowerUp SYBR Green Mastermix, Applied Biosystems) in an Applied Biosystems QuantStudio 6 Flex system in a 384-well format. Relative levels of PUS7 mRNA was normalized to GAPDH control and calculated using the ΔΔCT method (Liva 2001).

### Ribosome footprinting, sequencing, and mapping

Ribosome footprints were isolated and library prepped according to^60,82^. Briefly, cells were treated with Homoharringtonine and harvested as described in the run-off section. After normalizing lysate density by absorbance at 206 nm, an equal volume of each sample lysate was incubated with 3 units of RNAse I (Invitrogen) per optical density of lysate. Digestion was carried out at 24C for 30 minutes followed by the addition of an equivalent number of units of SUPERaseIn (Invitrogen) to RNAse I and then ultracentrifuged and fractionated to isolate the monosomes as described in the polysome profiling section. After RNA extraction, footprints were run on a denaturing 5M Urea 15% acrylamide gel and gel extracted. Followed by PNK treatment and ligation with preadenylated linker. Samples are then pooled for rRNA pulldown (siTools; Human riboPools), followed by Reverse transcription using SUPERScript IV (Invitrogen). cDNAs are circularized using circLigase (Epicentre), and then the concentration of cDNA is determined by qPCR. Finally, libraries are PCR amplified and gel extracted on a non-denaturing 12% poly-acrylamide gel. After determining library quality using a bioAnalyzer, libraries were sent to Azenta for short read paired-end sequencing at ∼20*10^6^ reads per sample. Resulting fastq files were checked for read length distribution and read quality using fastqc before adapter trimming and read binning using cutadapt. Reads were deduplicated according to internal Unique molecular indicators at their 3’ ends also using cutadapt before aligning to the genome using STAR. Aligned reads were then imported into R for downstream analysis

### Ribo-seq codon occupancy analysis

The aligned Ribo-seq Bam files were imported into R using the Samtools package and converted in the GenomicRanges. The annotations (hg38 gencode v46) and Genomic coordinates used were subset to only those encoding CELF2-sensitive transcripts. Reads were then filtered to read lengths which had an in-frame p-site percentage > 40% before generating read-offsets and p-site data using RiboWaltz functions. A-site and P-site codon usage plots were generated using RiboWaltz functions as well.

### Polysomal RNA sequencing sample preparation

Cell lysates and Polysomal mRNAs were extracted as described above (See: Ribosome run-off polysome profile/ Polysomal RNA extraction), and fractions from the monosome, low molecular weight polysomes, and high molecular weight polysomes were checked for RNA quality using a bioanalyzer chip (RIN > 8). Samples were then sent to Azenta for library preparation and sequencing on an Illumina short read sequencing flow-cell at ∼12*10^6^ reads/ sample with 150nt paired end reads. After sequencing, reads were trimmed using cutadapt, and pseudoaligned to the transcriptome (hg38_v94) using salmon.

### Nuclear-cytoplasmic fractionations

Protein fractionations were carried out using the NE-PER kit (Thermo scientific) according to manufacturer instructions.

### Polysomal mRNA-seq analysis

Transcripts with fewer than 10 reads across all conditions were filtered from the dataset. Differential transcript abundance between WT and shCELF2 fractions were determined Using DESeq2 (1.44.0) using standard analytical parameters. All non-coding transcripts were filtered from these data. CELF2-sensitive mRNAs were determined by filtering the data as follows: |Monosome L2FC| <= 1, High Molecular Weight Polysomes L2FC >= 1.5 or Low Molecular Weight Polysomes L2FC >= 1.5, with a corresponding adjusted p value <= 0.05.

### Global codon usage analysis & PUS7 UNUAR motif analysis

To generate a comparison set, we used the MatchIt R package (4.7.2), which assigns a set of gene comparators to a query set based on the base mean expression of the query set across all polysome fractions. The transcript annotation database (AH116860) was selected using the AnnotationHub R package (3.12.0), genomic coordinates were then used to extract CDS sequence data for each transcript using the ensembledb package (2.28.1). Using the CoRdon package (1.22.0), a codon table was generated logging transcript codon usage, which was then normalized to the total number of codons in each transcript. The distribution of codon frequencies was then plotted by box plot, and the significance of each comparison was determined by a Wilcoxon rank-sum test. This same analytical pipeline was used to analyze the trimer usage in the +1 and +2 reading frames, with the addition of either 1 “A” or 2 “AA”s at the start of each transcript (complemented by extra A’s at the end of the transcript to sum to three total A’s added).

Using the same transcript sequences collected above, instead of generating a codon table, the frequency of all “UNUAR” containing motifs (N = any nucleotide, R = A or G) were counted across the transcripts, agnostic to reading frame, and normalized to the length of the transcript itself. The frequency of these motifs across the transcripts were plotted by box plot, and the significance of the comparison was determined by a Wilcoxon rank-sum test.

### tRNA seq

Jurkat cells were transfected and stimulated as described in the Amo transfection section before harvesting RNA and protein. PUS7 KD efficiency was determined by western blot, before proceeding with tRNA isolation. Total RNA was first extracted as described in the total RNA extraction section, before deacylation at pH 9 and 37C for 30 minutes. Small RNAs were then extracted by Zymo RNA clean-n-concentrator column as described by the manufacture, and run on a gel to assess purity before splint-end linker ligation and direct RNA sequencing on a Nanopore flow cell. The mismatch percentage was calculated as the proportion of reads deviating from the known sequcne for any reference uridine position.

### 3’-RACE

SMARTer RACE 5’/3’ Kit (Takara Biosciences) kit according to the manufacturer’s protocol and cDNA were analyzed on agarose gels.

### PU7 UTR Luciferase reporters

The PUS7 UTRs were amplified from genomic DNA using KAPA high-fidelity polymerase (TakaraBio) according to manufacture directions, and integreated into the Psi Check backbone. Either the short or Long PUS7 UTR were inserted downstream of the Renilla luciferase CDS.

125 ng of plasmid (Empty Vector, Long UTR, Short UTR) was then delivered using Lipofectamine 2000 to HEK293T cells seeded in 96 well plates. Transfections were run in technical triplicates. At 8,12, and 24 hours, cells were lysed using the Promega Dual luciferase kit according to manufacture instructions followed by reading the plate luminescence using a Tecan Spark plate reader. renilla signal was divided by firefly from the same well, then averaged and normalized to signal in the empty vector control. The significance of each comparison was determined by unpaired two-tailed t-test.

### Codon luciferase reporter

6 repeats of a CELF2-sensitive codon were restriction cloned just after the translation start site of Nano luciferase, 6 repeats of a CELF2-insensitive codon were restriction cloned just after the translation start site of firefly luciferase. 10 µg of reporter plasmid DNA were then electroporated into 10*10^6^ Jurkat cells, then cells were allowed to recover for 12 hours in RPMI 1640 + 10% heat-inactivated FCS with doxycycline (to induce CELF2 KD). Transfections were performed in duplicate. Cells were then stimulated with PMA for 48 hours. Cells were then pelleted (300G;4C;5 mins) and resuspended in 1ml RPMI. 80µL of cells from each condition were aliquoted into individual wells in a 96-well plate (in technical triplicate) and henceforth treated according to Dual-Nano Luciferase kit instructions (Promega). Plate luminescence was read on a Tecan Spark plate reader. Nano luciferase signal was divided by firefly signal from the same well and normalized to empty vector control signal. Normalized Nano/firefly signal was averaged across 3 independent replicates and then significance values were generated by unpaired students two-tailed t-test in Excel.

### Discovery of CELF2-processed mRNAs encoding translation associated genes

All significant splicing (|ΔPSI| > 20%, and adusted p value <= 0.05) or polyadenylation (|ΔPAS usage| > 20%, and adjusted p value <= 0.05) events from the previously published RNA-sequencing data were passed into R and all associated KEGG annotations for these genes were acquired using the KEGGREST R package. All KEGG annotations considered translation associated are as follows: Protein folding catalysts and chaperones, Ribosome biogenesis, ribosomal proteins, translation factors, amino acid biosynthesis, tRNA charging, and tRNA biogenesis. The resulting list of translation associated alternatively processed mRNAs are included in **Figure S3A**.

## ACKNOWLEDGEMENTS

We wish to thank Dr. Rajan Jain (U Penn) for the human iPSC and cardiomyocytes. KWL and TRC were funded by R35 GM118048.

---

**Figure S1:**
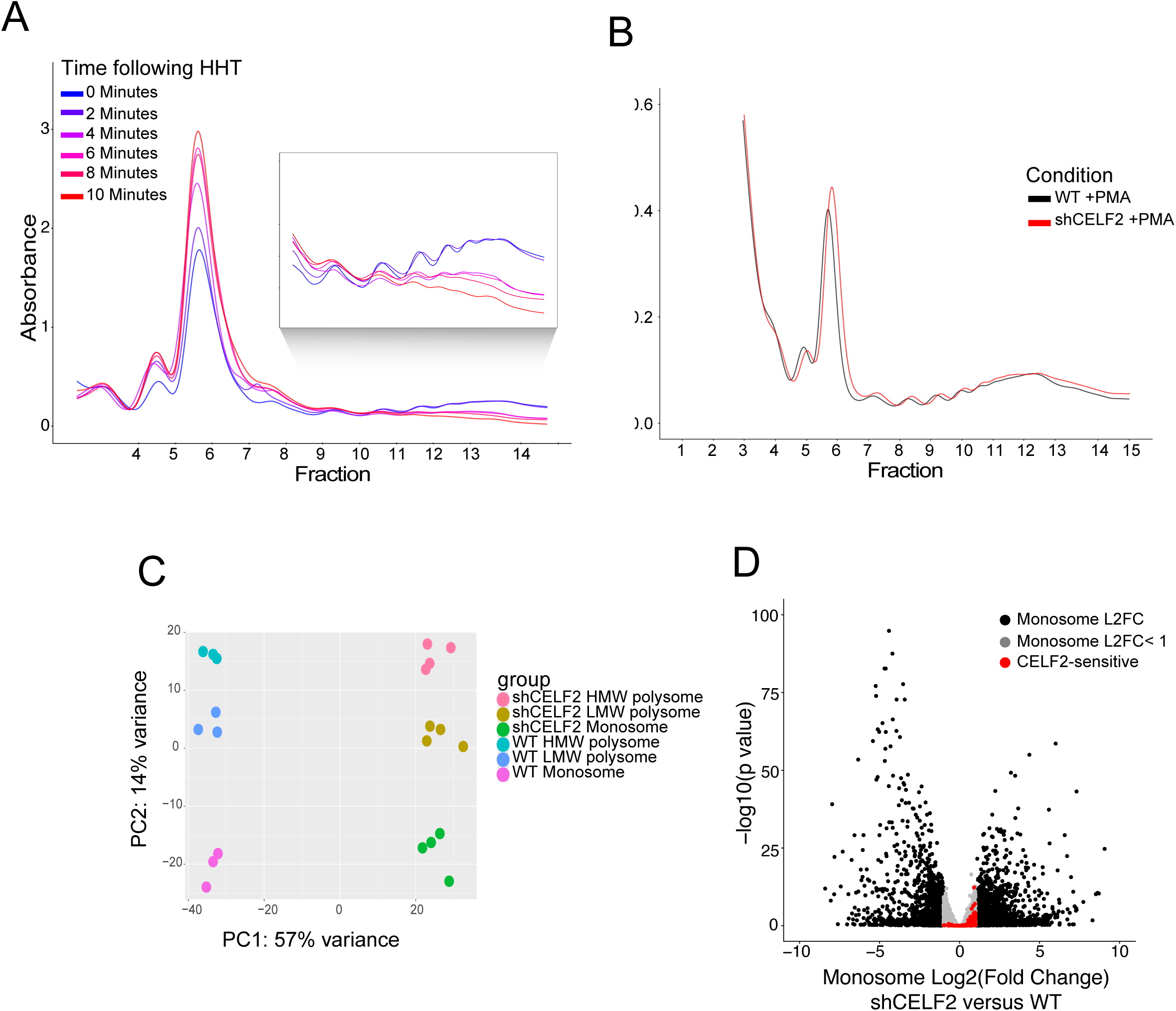
**A:** Polysome traces from stimulated WT cells treated with homoharringtonine for increasing lengths of time. Trace color indicates length of homoharringtonine treatment, X-axis indicates the profile fraction number, and y-axis is the absorbance at 260nM. Small window zooming into the polysomes from the same samples is just placed just above the unzoomed region. **B:** Polysome traces from stimulated WT cells and stimulated shCELF2 cells treated with homoharringtonine for 8 minutes. Trace color indicates condition, X axis indicates the distance of the profile traversed, and y-axis is the absorbance at 260nM. **C:** PCA plot separating polysomal mRNA-seq samples by the 500 msot variable genes. Dot color indicates condition, shade indicates polysome fraction. PC1 is on the x-axis, PC2 is on the y-axis, with the corresponding percentage of variance covered by each PC in parenthesis. **D**: Volcano plot of all transcripts separated by their Monosome log2(Fold change) between stimulated WT and CELF2 depleted conditions on the x-axis, and -log10(adjusted p value) on the y-axis. Grey dots are any genes with a |monosome Log2(fold change)| <= 1, all red dots are CELF2-sensitive genes.

**Figure S2:**
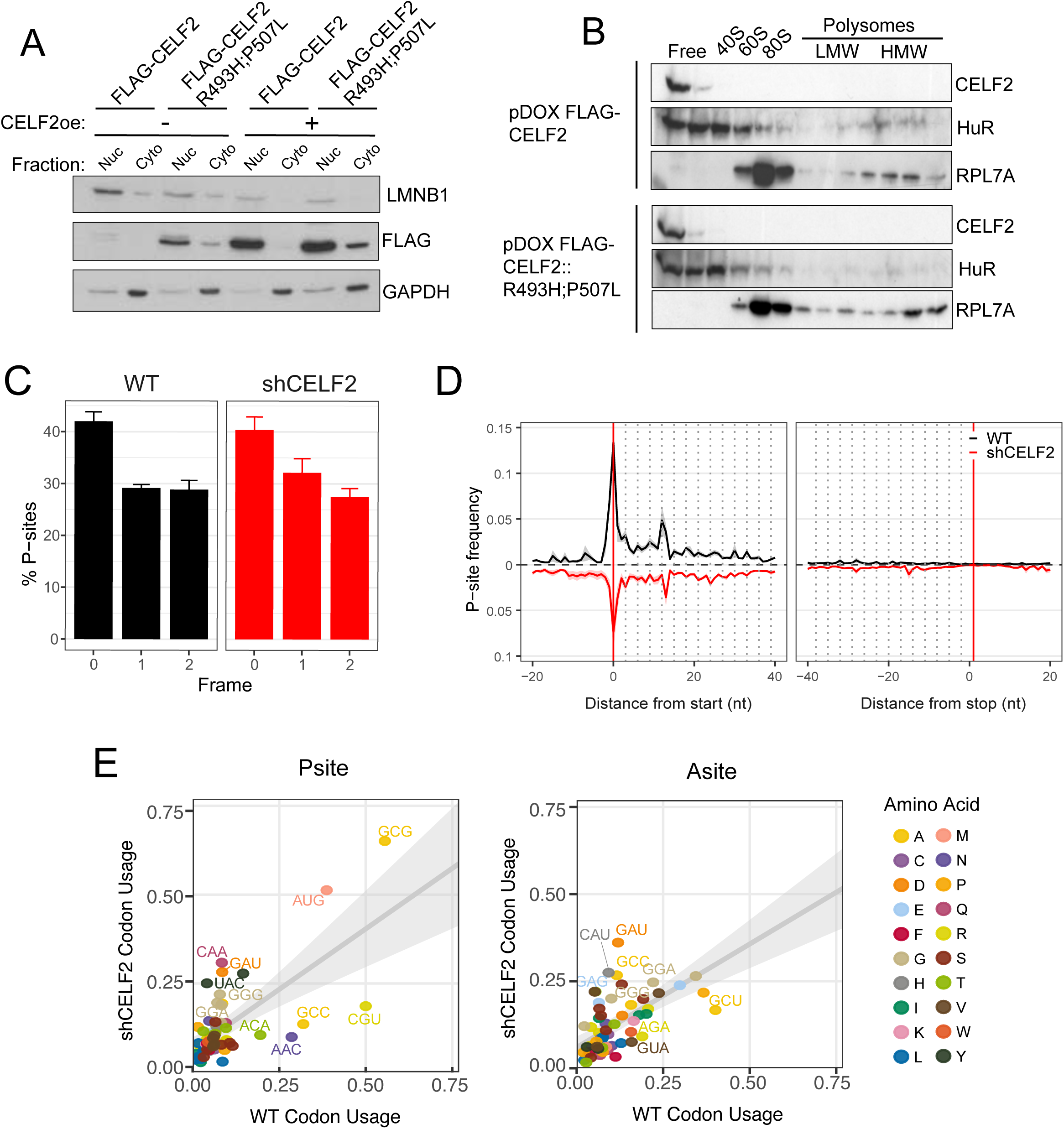
**A**: immunoblot validations of the nuclear and cytoplasmic localization of ectopic FLAG-tagged CELF2 as well as mutant CELF2::R493H;P507L. Nuclear resident marker was LMNB1, and cytoplasmic resident marker was GAPDH. **B**: Polysomal immunoblots using ectopic FLAG-tagged CELF2 as well as mutant CELF2::R493H;P507L. HuR is a protein known to associate with polysomal mRNAs. RPL7A is a component of the 60S ribosome subunit. **C**: Ribosome footprint distributions included in downstream analyses from stimulated WT and CELF depleted (shCELF2) cells. footprint length is on the x-axis, percentage of the dataset comprised of each footprint length is on the y-axis. Color indicates condition **D:** percentage of ribosomal footprints in each reading frame across all CELF2-sensitive transcripts found in stimulated WT and CELF depleted (shCELF2) cells. The reading frame is given on the x-axis, and the percentage of reads in the dataset for each reading frame is shown on the y-axis. Color indicates condition **E**: Meta-plot of ribosomal reads across all CELF2-sensitive transcripts in stimulated WT and CELF depleted (shCELF2) cells around the translation start site (TSS) and termination site (TTS). X-axis shows distance from TSS/ TTS, y-axis shows p-site frequency, color indicates condition. **F:** Scatter plot depicting the codon occupancy of the ribosome P-site (**C**) and A-site (**D**) as measured by Ribo-seq in CELF2-depleted (shCELF2) versus WT cells. Color indicates the amino acid the codon encodes for.

**Figure S3:**
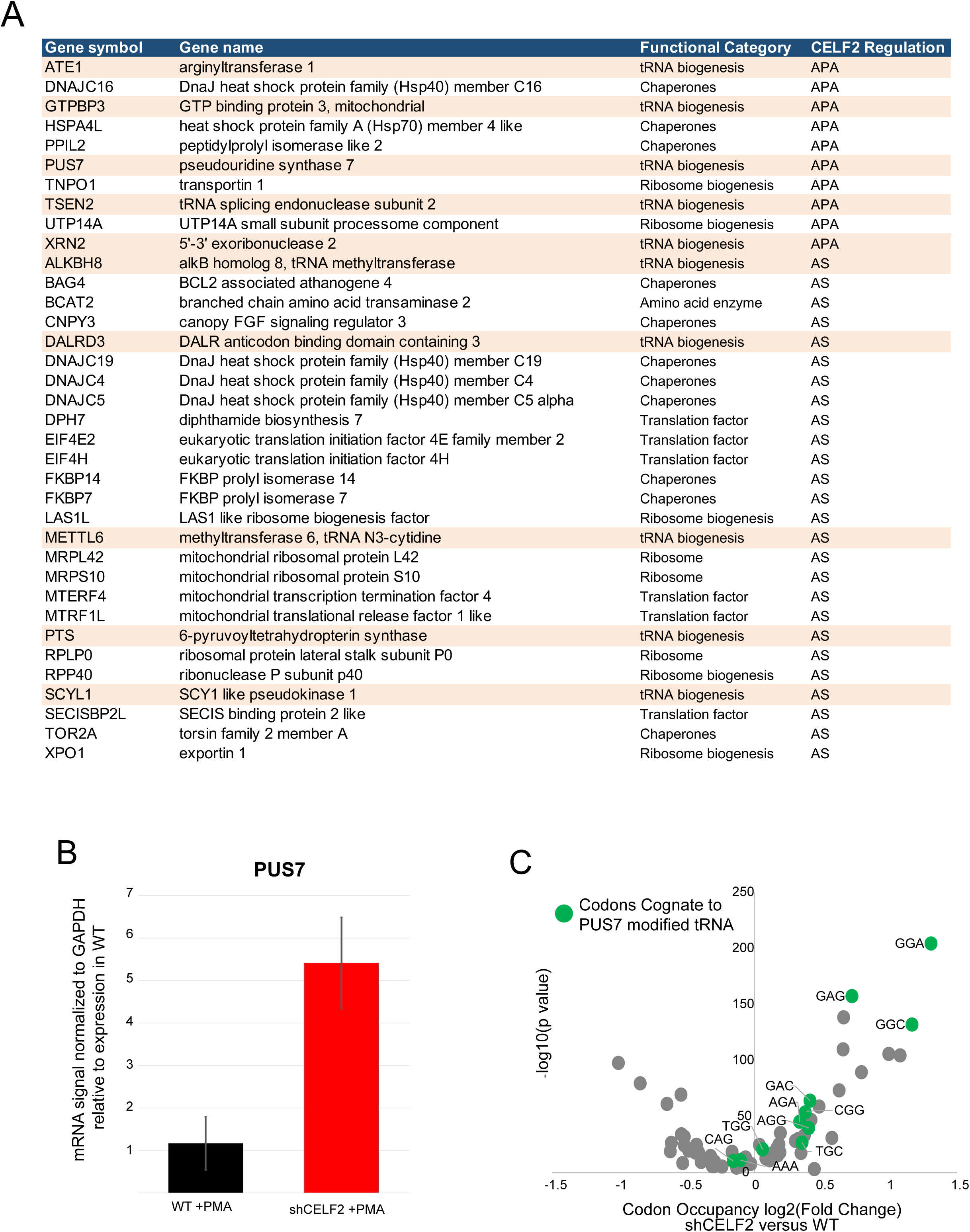
**A:** data table of previously published alternatively processed mRNAs whose processing is dependent upon CELF2, and are annotated by KEGG as translation associated (see Functional Category column). Gene symbol, gene name and the nature of the CELF2-driven alternative processing event are given. Rows highlighted in orange are related to tRNA biogenesis or function. **B:** qPCR of PUS7 mRNA in stimulated WT and CELF depleted (shCELF2) cells, condition is on the x-axis, GAPDH normalized mRNA signal is plotted on the y-axis. **C:** Scatter plot of all 64 codons occupancy in the Ribo-seq data transcriptome wide. Codons are plotted by their occupancy Log2(fold change) in stimulated WT versus CELF2 depleted (shCELF2) cells on the x-axis and -log10(adjusted p value) on the y-axis. Codons which are shown in the literature to be modified by PUS7 are highlighted in green.

**Figure S4:**
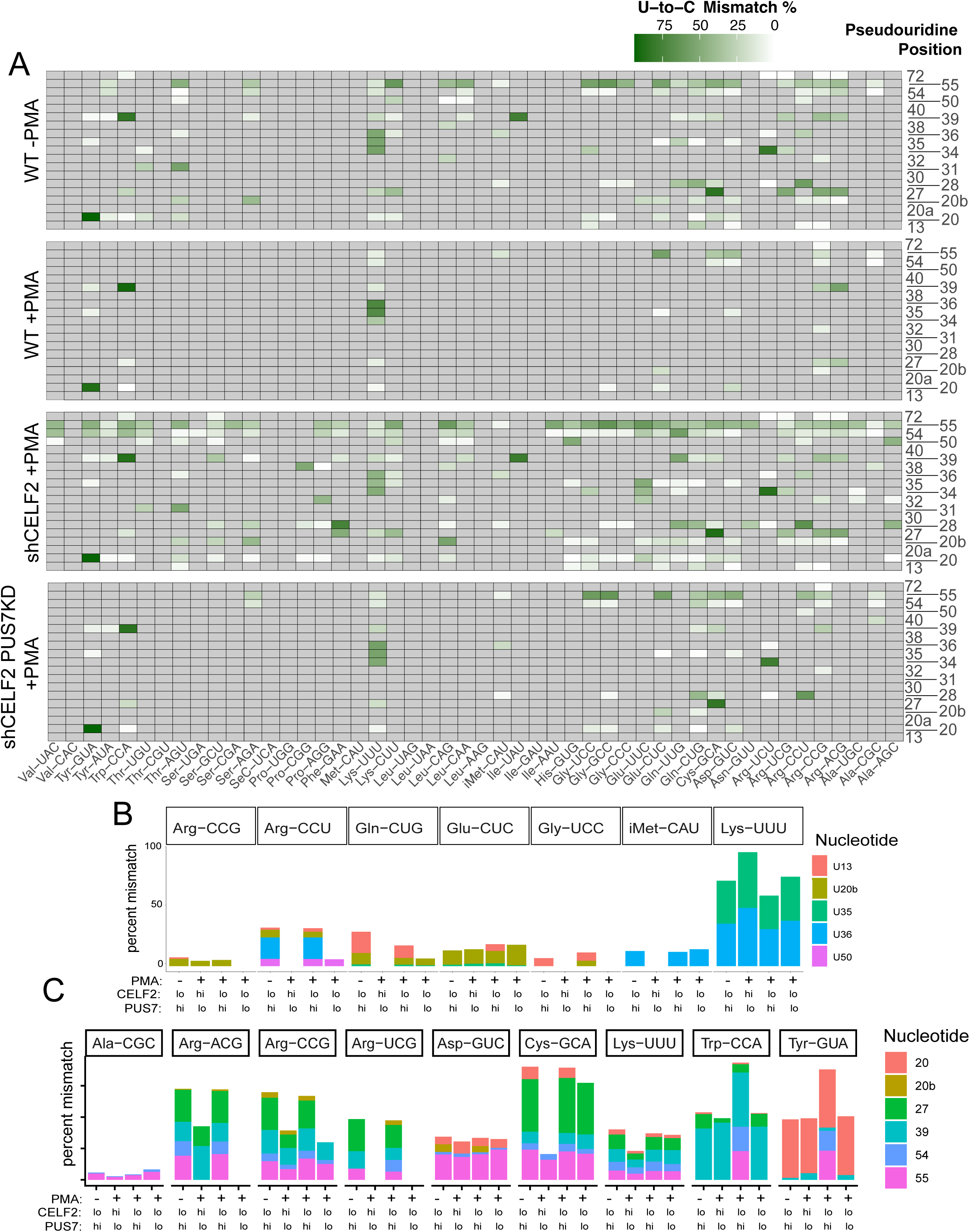
**A**: Heatmaps of all U-to-C mismatch rates, indicative of pseudouridine, in nanopore sequencing reads, comparing tRNAs derived from unstimulated Jurkat cells (WT-PMA), PMA-stimulated cells (WT +PMA), PMA-stimulated shCELF2 cells (shCELF2 +PMA), and PMA-stimulated shCELF2 PUS7 KD double knockdown cells (shCELF2 PUS7KD +PMA). The x-axis shows the tRNA species which the modified site was mapped to and the y-axis shows tRNA nucleotide position. Grey cells represent insufficienct data for mismatch calling. **B,C**: stacked bar graphs of total U-to-C mismatch rates across multiple nucleotide positions faceted by tRNA species. X-axis indicates the conditions (in terms of PMA stimulation status, CELF2 levels, and PUS7 levels) of the sequencing data, the y-axis shows the U-to-C mismatch rate, and the color of each segment of the bars represents each nucleotide position’s contribution to the total levels of U-to-C mismatches for the tRNA species. Nucleotides represented in **B** are known to be modified by PUS7 and nucleotides represented in **C** are not known to be modified by PUS7.

**Figure S5:**
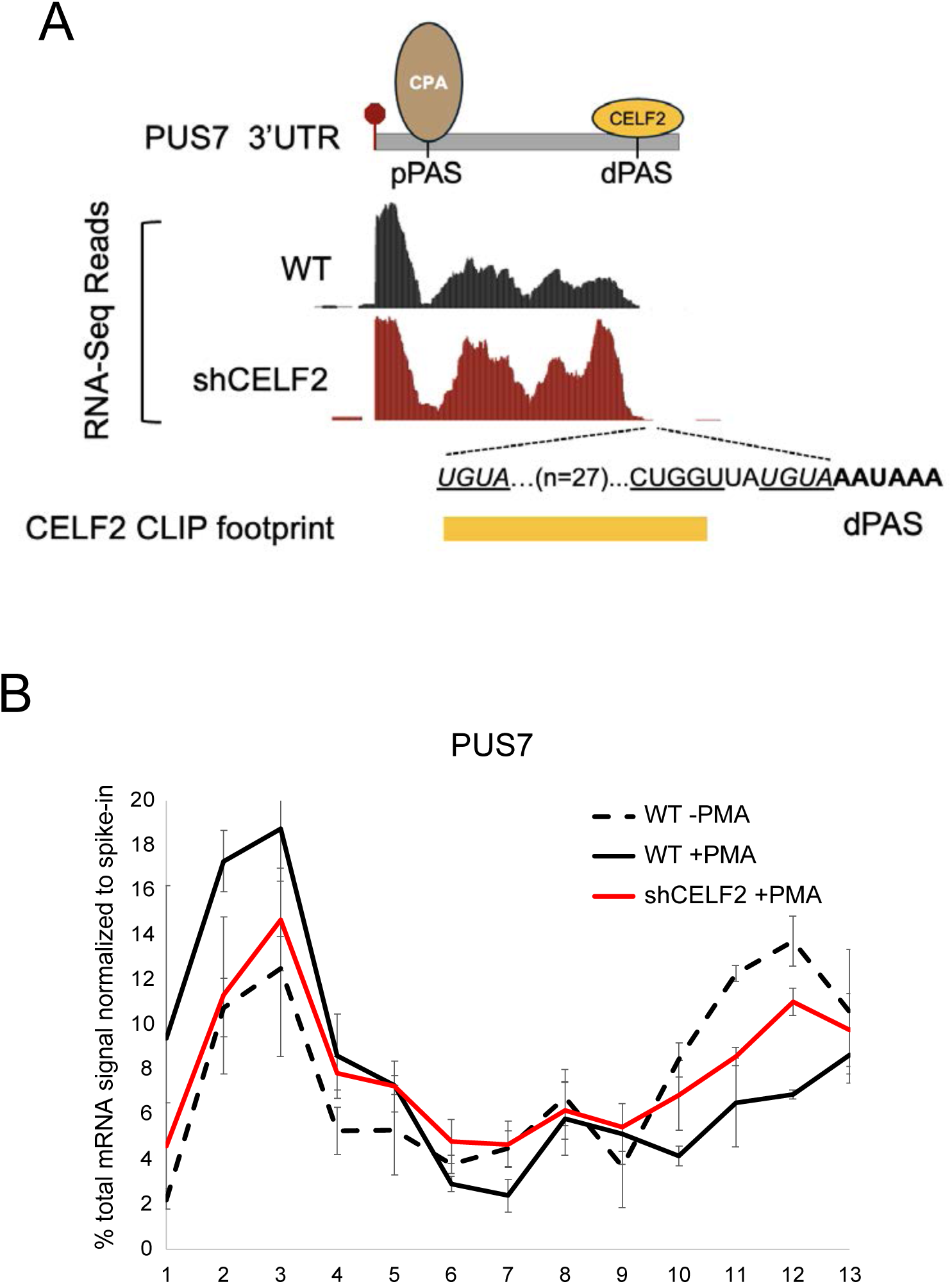
**A:** RNA-Seq and CLIP-Seq data for PUS7 3’UTR. Top is schematic of the PUS7 3’UTR and proposed binding of the cleavage and polyadenylation machinery (CPA) in the presence of CELF2. RNA-Seq reads are from PMA-stimulated wildtype (WT) or CLEF2-depleted (shCELF2) cells aligned under the schematic. A detail of the sequence immediately upstream of the distal PAS (dPAS) is shown below. CELF2 binding motifs are underlined and UGUA enhancers of CPA association/function are in italics. The footprint of the CELF2 CLIP signal is aligned under the sequence details. **B:** RT-PCR quantifications of PUS7 mRNA signal across a polysome profile after ribosome run-off in unstimulated wildtype (WT), PMA-stimulated WT, and PMA-stimulated CELF2-depleted (shCELF2) cells. mRNA signal is normalized to a GFP spike-in control and expressed as a percentage of total profile signal.

